# Assessing the effect of biogeography on the evolutionary conservatism of species interactions

**DOI:** 10.64898/2026.11.30.770173

**Authors:** Yanis Ibos, Adrien Sagnard, Benoît Perez-Lamarque

## Abstract

Species interactions between two ecological guilds often exhibit phylogenetic structure, a pattern usually attributed to conserved traits. Yet, because species can only interact if they co-occur, and geographic distributions are themselves phylogenetically conserved, biogeography alone can generate (co)phylogenetic signals in interaction networks. This confounding effect is rarely tested. Here, we develop a permutation-based framework to assess the potential contribution of biogeography to phylogenetic structure in interaction networks, by shuffling species among phylogenetic tips only when they share the same biogeographic area. Simulations show that our framework distinguishes scenarios where biogeography contributes to (co)phylogenetic signal from those where it does not. In vertebrate gut microbiomes, phylosymbiosis persists after accounting for biogeography, whereas the weak cophylogenetic signal between plants and mycorrhizal fungi is no longer significant and could be partly attributed to biogeography. Implemented in the R-package EVOLI, our framework helps separate biogeographic constraints from other processes shaping species interactions.

## Introduction

No insect can pollinate a plant if they do not co-occur in space and time (Olesen *et al*. 2011). This trivial fact has important consequences for the structure of species interaction networks. Indeed, species interaction networks are rarely randomly structured (Bascompte & Jordano 2007), and when considering the phylogenetic relationships among interacting guilds, some degree of phylogenetic structuring is often observed (Rezende *et al*. 2007; Hembry & Weber 2020). It has been documented in mutualistic networks, such as pollination and seed dispersal (Aizen *et al*. 2016; Hutchinson *et al*. 2017; Fuzessy *et al*. 2022), in antagonistic interactions, including herbivory and parasitism (Hadfield *et al*. 2014; Fontaine & Thébault 2015; Hayward *et al*. 2021; Krasnov *et al*. 2022), and in plant- or animal-associated microbiomes, where it is known as phylosymbiosis (Martos *et al*. 2012; Brooks *et al*. 2016; Lim & Bordenstein 2020; Song *et al*. 2020; Armstrong *et al*. 2022). This phylogenetic structuring of species interactions can take different forms (Figure 1a) (Peralta 2016; Blasco-Costa *et al*. 2021; Perez-Lamarque & Morlon 2024). The least constrained pattern is phylogenetic signal in species interactions, whereby closely related species within one clade tend to interact with similar partners. A stronger pattern is cophylogenetic signal, whereby closely related species tend to interact with closely related partners in both clades. Finally, phylogenetic congruence represents the strongest pattern, whereby the phylogenetic trees of the two interacting guilds tend to mirror each other. Different methods have been developed to assess these patterns, including Mantel tests for phylogenetic signal (Rezende *et al*. 2007; Perez-Lamarque *et al*. 2022), ParaFit and PACo for cophylogenetic signal (Legendre *et al*. 2002; Balbuena *et al*. 2013), and eMPRess and TreeMap for phylogenetic congruence (Page 1995; Santichaivekin *et al*. 2021).

**Figure 1:**
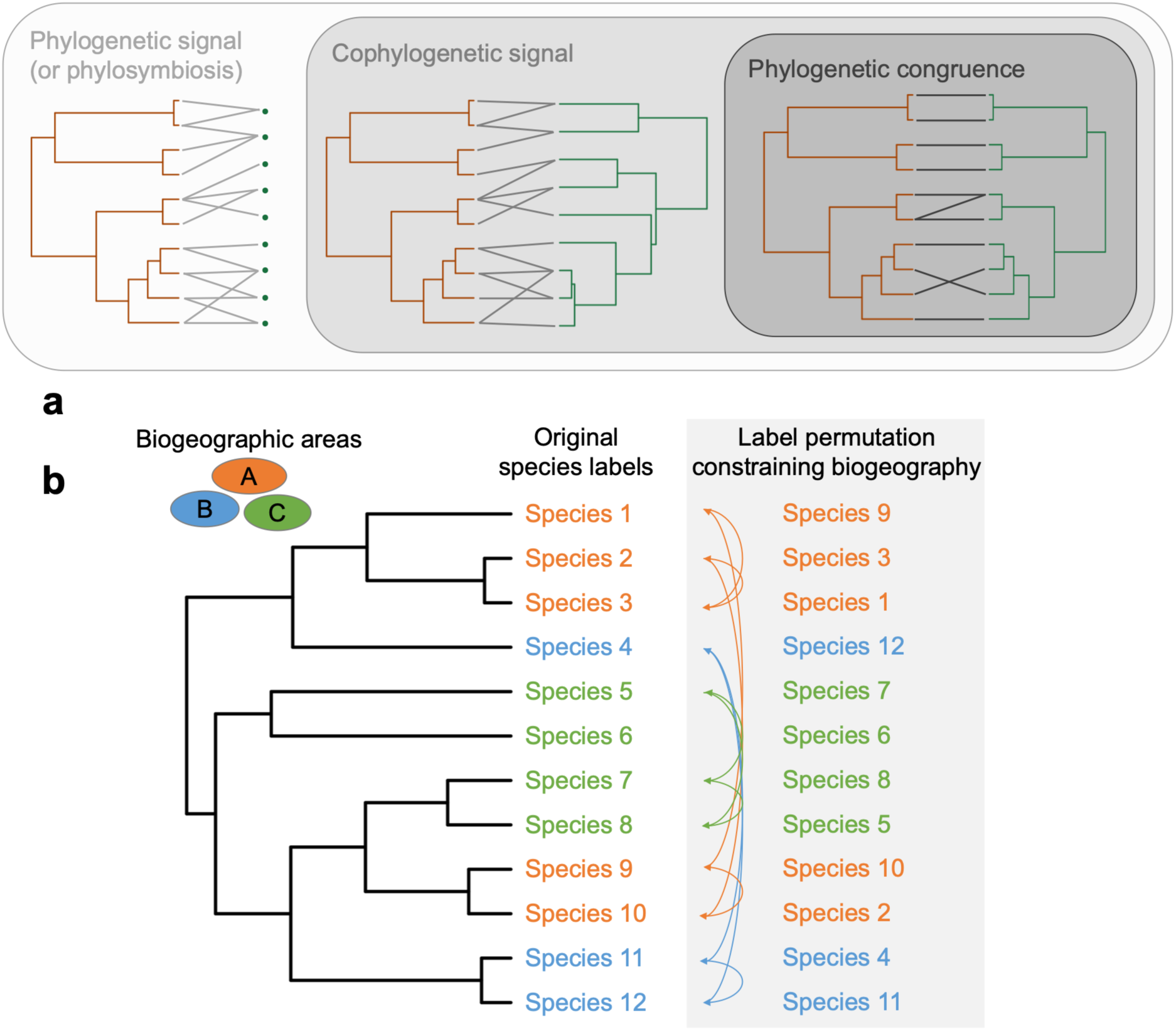
Phylogenetic patterns of species interactions (a) and an example of biogeography-based permutations (b). (a) For each type of phylogenetic pattern, host lineages are shown in orange and symbiont lineages in green. Interactions between extant species are indicated by grey lines. Grey boxes illustrate the nested relationships among the different patterns: phylogenetic congruence implies cophylogenetic signal, which in turn implies phylogenetic signal in species interactions (Figure 1a). **(b)** Biogeography-based permutations. Each host species is assigned to a single biogeographic area, indicated by color. Species assigned to the same biogeographic area are randomly shuffled among the tips of the phylogenetic tree, generating new assignments of species labels to the tree.

These patterns can be generated by different processes affecting the assembly and evolution of interaction networks (Althoff *et al*. 2014; Poisot *et al*. 2015; Dismukes *et al*. 2022; Perez-Lamarque & Morlon 2024). Phylogenetic conservatism in species interactions is often interpreted as evidence of trait matching involving phylogenetically conserved traits (Ibanez *et al*. 2016; Mazel *et al*. 2018). Indeed, closely related species often share similar traits, which can generate phylogenetic structure in interaction networks when interactions are driven by trait matching. Yet, many other mechanisms can contribute to this phylogenetic structuring. Among them, biogeography can produce the same patterns of phylogenetic structure in interaction networks assembled at large geographic scales. Because closely related species tend to occupy the same regions, closely related potential partners are more likely to co-occur, and phylogenetic structure in species interactions can emerge simply from the phylogenetic conservatism of species geographic distributions (Althoff *et al*. 2014; Thompson 2019; Perez-Lamarque & Morlon 2024). If biogeography is not accounted for, patterns arising simply from biogeographic constraints may be misinterpreted as evidence of trait matching or codiversification. Partial Mantel tests have been proposed to disentangle spatial effects from the effect of interest, but their performance has been questioned (Harmon & Glor 2010; Guillot & Rousset 2013). Thus, although biogeography is often proposed as an important factor, no standard approach currently exists to evaluate and quantify its potential contribution to phylogenetic structure of species interactions.

Null models are useful tools in ecology for evaluating the contribution of a given factor to an observed pattern by randomizing the data in a way that preserves the properties associated with that factor while breaking other aspects of the data (Gotelli 2000; Gotelli & Ulrich 2012; Blüthgen & Staab 2024). In the context of phylogenetic patterns, commonly used permutations shuffle randomly species identities across the tips of a phylogenetic tree to generate a null expectation under the assumption of no phylogenetic dependence (Rezende *et al*. 2007; Perez-Lamarque *et al*. 2022). Yet, such null models do not account for biogeographic repartitions, and can generate shuffled interactions between species that do not spatially cooccur.

Here, we propose a permutation-based framework that shuffles species among the tips of a phylogenetic tree only when they share the same biogeographic distribution. This generates null expectations for the phylogenetic structure of species interactions arising solely from biogeographic constraints. By comparing observed patterns with both unconstrained and biogeography-constrained null expectations, we can quantify the potential contribution of biogeography to the observed phylogenetic structure of species interactions. We evaluated the robustness of our approach using a range of simulated scenarios in which (co)phylogenetic signal arises or not from biogeography. We then applied it to contrasting systems: the gut microbiomes of birds and mammals, where phylosymbiosis has been reported (Song *et al*. 2020; Perez-Lamarque *et al*. 2023), and the arbuscular mycorrhizal symbioses, where cophylogenetic signal is frequently detected (Bodin *et al*. 2026). We implemented our framework in the R package EVOLI, providing a straightforward way to assess the contribution of biogeography whenever (co)phylogenetic signal is tested.

## Methods

### Assessing the role of biogeography in phylogenetic structuring of species interactions using permutations

Given a bipartite interaction network between two guilds, referred to as hosts and symbionts, together with the phylogenetic trees of both guilds, we considered three complementary methods to test for phylogenetic structure in species interactions.

First, we considered Mantel tests to assess phylogenetic signal in species interactions, e.g., whether closely related host species tend to interact with similar symbiotic partners. Mantel tests measure the correlation between host phylogenetic distances and ecological distances describing differences in symbiotic partners between host pairs (Mantel 1967; Rezende *et al*. 2007). Ecological distances can be calculated using different beta-diversity metrics (e.g. Jaccard or Bray-Curtis), with or without accounting for interaction strength. Pearson’s correlation coefficient *R* is computed and null expectations are then obtained by randomly shuffling the tip labels of the host phylogenetic tree and computing the correlation *R_null_* for each randomized dataset. The p-value is calculated as the proportion of randomized correlations, *R_null_*, greater than or equal to the observed correlation *R_obs_*, with *p* < 0.05 indicating significant phylogenetic signal.

Second, we considered PACo and ParaFit to assess cophylogenetic signal in species interactions, *i.e.* whether closely related host species tend to interact with closely related symbiotic partners. PACo relies on a Procrustean representation of the phylogenetic distance matrices of the two interacting guilds (Balbuena *et al*. 2013), whereas ParaFit relies on a fourth-corner statistic (Legendre *et al*. 2002). They generate statistics that measure the strength of cophylogenetic signal: R^2^ for PACo (ranging from 0 to 1 when running a symmetric Procrustean superposition (Blasco-Costa *et al*. 2021)) and the ParaFitGlobal statistic for ParaFit (which is unbounded). Cophylogenetic signal is often evaluated by comparing the observed statistics with null expectations obtained by permuting the species labels in one of the phylogenetic trees, as in Mantel tests.

Third, we used eMPRess to assess phylogenetic congruence between host and symbiont trees (Santichaivekin *et al*. 2021). This event-based reconciliation method uses maximum parsimony to infer host-transfer, duplication, and loss events that explain incongruences between the codiversifying host and symbiont phylogenies. Phylogenetic congruence is considered significant when (i) the total parsimony cost is lower than 95% of costs obtained from randomized datasets generated by permuting host species labels, and (ii) fewer host-transfer events than cospeciation events are inferred (Groussin *et al*. 2017; Perez-Lamarque & Morlon 2023).

To assess the expected effect of biogeography on the phylogenetic structure of species interactions, we introduced a new permutation-based null model. In addition to the unconstrained permutations described above, which generate null expectations by randomly shuffling species labels across the host tree, referred to as “H0”, we considered a permutation scheme that accounts for the biogeography of host species. This scheme generates null expectations while preserving the biogeographic structure of the host species, such that species can only be shuffled among other species occupying the same area (Figure 1b). In practice, each host species is assumed to occur in a single biogeographic area, and host species labels are randomly permuted within each area. We refer to the resulting null distribution of the test statistics as “H0 biogeo”.

Although we describe the approach using the hosts, it is symmetrical and the permutations can instead be performed on the symbiont tree. By default, 10,000 permutations were considered for each null model. The functions implementing these approaches are available in a new R-package EVOLI (EVOLution of species Interactions). Building upon the R-packages APE (Paradis *et al*. 2004), paco (Hutchinson *et al*. 2017), and RPANDA (Morlon *et al*. 2016), the functions mantel_test(), PACo_test(), and parafit_test() implement the corresponding tests, with the “shuffle” and “biogeo” options generating the “H0” and “H0 biogeo” null models, respectively. We then developed a function compare_null_models() to plot the null distributions of the test statistic under “H0” and “H0 biogeo” and to compare them with the observed test statistic.

### Testing the approach using simulations

To test our ability to identify the contribution of biogeographic conservatism to phylogenetic structure in species interactions, we simulated different scenarios.

First, in “Simulation 1”, (co)phylogenetic signal in species interactions arises from biogeography alone. We assumed that, over evolutionary time, species evolve and disperse between biogeographic regions at rates that generate a phylogenetic signal in species distributions, such that closely related species tend to occur in the same areas. We then assumed that only species occurring in the same area can interact, and that interactions occur randomly among these species.

Second, in “Simulation 2”, (co)phylogenetic signal arises from a combination of biogeographic conservatism and conservatism of traits involved in trait matching. We assumed that biogeography is evolutionarily conserved during species evolution, as in “Simulation 1”, and added a trait-matching effect. Species occurring in the same area interact according to a trait-matching function rather than randomly. Present-day host-symbiont interactions are more likely between hosts and symbionts with similar trait values. These traits evolve independently along the host and symbiont phylogenies according to Brownian motion, following Perez-Lamarque & Morlon (2024). Consequently, closely related hosts and closely related symbionts tend to occur in the same biogeographic areas and have similar trait values, thereby generating (co)phylogenetic signal in species interactions.

Third, in “Simulation 3”, (co)phylogenetic signal arises from the conservatism of traits involved in trait matching, in the absence of biogeographic conservatism. In this scenario, host biogeography is not evolutionarily conserved, and symbionts are widespread across several biogeographic areas. Species interact according to the same trait-matching function as in “Simulation 2”, with traits evolving according to Brownian motion.

Finally, in “Simulation 4”, biogeography is not evolutionarily conserved in hosts, symbionts can occur across several biogeographic areas, and species interactions occur randomly among co-occurring species.

For each scenario, we performed 2,000 simulations. To account for variation in species richness, we randomly selected the number of extant symbiont species for each simulation between 20 and 200, and the number of host species, between 20 and the number of extant symbiont species. This reflects our assumption that symbiont clades are generally more species-rich than host clades.

We selected between 3 and 5 biogeographic areas and simulated ancestral biogeographic distributions along each phylogeny. We assumed that each species occupies a single biogeographic area at any given time and that shifts between areas occur instantaneously according to a continuous-time Markov process with a constant rate, *b*. We simulated biogeographic evolution using the sim.Mk() function from the R-package phytools (Revell 2012), with the rate of biogeographic shifts sampled between 0.005 and 0.015 for Simulations 1 and 2 (moderate rates that generate phylogenetic conservatism in species distributions) and between 1 and 1.5 for Simulations 3 and 4 (high rates, resulting in no phylogenetic conservatism in species distributions). In Simulations 3 and 4, symbionts were assumed to be widespread, potentially occurring across all biogeographic areas, reflecting their high dispersal capacity. Their biogeographic evolution was therefore not modelled.

In Simulations 2 and 3, we assumed that host and symbiont traits evolved independently under Brownian motion, and interactions were assigned according to trait matching between co-occurring species (following Yoder & Nuismer 2010; Maliet *et al*. 2020; Perez-Lamarque & Morlon 2024). In Simulations 1 and 4, interactions were assigned randomly among co-occurring species.

To assess the robustness of our approach when species can occupy multiple biogeographic areas, we considered “Simulation 5”, an extension of “Simulation 1”, in which we relaxed the assumption that each species occurs in only one area. Biogeographic ranges were allowed to expand or retract during lineage evolution, with a dispersal rate to new areas of 0.015 and a local extinction rate of 0.010. We constrained species to occur in at least one area. For present-day species occurring in multiple areas, we randomly selected one area to represent their biogeographic distribution when generating the “H0 biogeo” null model.

More details on the simulations are available in Methods S1.

### Running analyses assessing (co)phylogenetic signal while accounting for biogeography

For each simulation, we ran the Mantel test on the host side, PACo, and ParaFit. We used both unconstrained permutations, which randomly shuffle host species labels (“H0”), and permutations constrained by host biogeography (“H0 biogeo”). For each test and each null model, we performed 10,000 permutations. A one-sided p-value was computed as the proportion of randomized test statistics greater than or equal to the observed statistic. We used a significance threshold of *α* = 5%, considering tests with p-values below 0.05 significant.

We then computed the standardized effect size (SES) for each null model, which quantifies the strength of the departure from the corresponding null expectation and is calculated as follows:

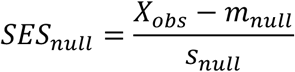

where *m_null_* is the mean of the randomized test statistic under the null model considered and *s_null_* its associated standard deviation. SES indicates both the direction and magnitude of the departure of the observation from the null expectation under each null model. A SES close to zero means that the observed value does not strongly deviate from the null expectation, whereas an absolute SES value greater than 2 indicates a substantial deviation (Gotelli & McCabe 2002).

We defined the fraction *f* of the original deviation that could be attributed to biogeography, as:

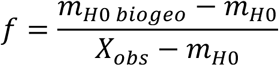

This fraction *f* indicates how much of the deviation from complete randomness is reduced when biogeography is taken into account, and therefore can be interpreted as the fraction of the signal that could be attributed to biogeography. Importantly, *f* is a statistical quantity defined from the permutation distributions and should not be interpreted as an estimate of the causal contribution of biogeography.

We finally compared the performance of our approach with that of partial Mantel tests, which assess phylogenetic signal in species interactions while accounting for the sharing of biogeographic areas. Partial Mantel tests were performed using the mantel.partial function from the R package vegan (Oksanen *et al*. 2016).

### Running the analyses assessing phylogenetic congruence while accounting for biogeography

Phylogenetic congruence was assessed using the command-line version of eMPRess. Biogeography-based permutations were first prepared using R (Methods S2). We reported p-values under both “H0” and “H0 biogeo”.

### Examples of empirical application

We applied our framework to assess the contribution of biogeography to (i) phylogenetic signal in bacterial gut microbiomes of birds and mammals and (ii) cophylogenetic signal between plants and their associated arbuscular mycorrhizal fungi.

Data on bacterial gut microbiome composition in birds and mammals, obtained through 16S rDNA metabarcoding, were extracted from Song *et al*. (2020) (Methods S3). For each host species, we assigned the biogeographic realm in which it was most frequently sampled and evaluated using Mantel tests the contribution of biogeography to the phylogenetic signal in gut microbiome composition, known as phylosymbiosis, previously reported in birds and mammals (Song *et al*. 2020; Trevelline *et al*. 2020; Perez-Lamarque *et al*. 2023).

Arbuscular mycorrhizal interactions were retrieved from the global-scale MaarjAM database (Öpik *et al*. 2010), and plant and fungal phylogenetic trees were obtained from Perez-Lamarque *et al*. (2020) (Methods S3). Cophylogenetic signal was assessed using PACo, with permutations that either constrained or not biogeography on the plant side.

For each empirical application, we assessed the uncertainty around the estimate of *f* by subsampling. We randomly selected 90% of the host species and recomputed *f* on each subsampling dataset. We replicated this procedure 100 times and reported the resulting 95% subsampling interval.

## Results

### Testing the approach using simulations

In Simulation 1 (cophylogenetic signal due to biogeography alone), we detected significant (co)phylogenetic signals in most simulated datasets under the null model randomly shuffling host species regardless of their biogeography (“H0”; Table 1). However, this signal was no longer significant under the null model constraining biogeography (“H0 biogeo”). On average, 5% of the simulations rejected “H0 biogeo”, corresponding to the expected false-positive rate given a significance level of *α* = 5%. Standardized effect sizes (SES) were centered on 0 under “H0 biogeo” and lower than under “H0”, where SES was on average greater than 2, for both Mantel tests and PACo (Figure 2). As a result, we correctly detected, on average, that 100% of the observed signal could be attributed to biogeographic structure (*f* = 1).

**Figure 2:**
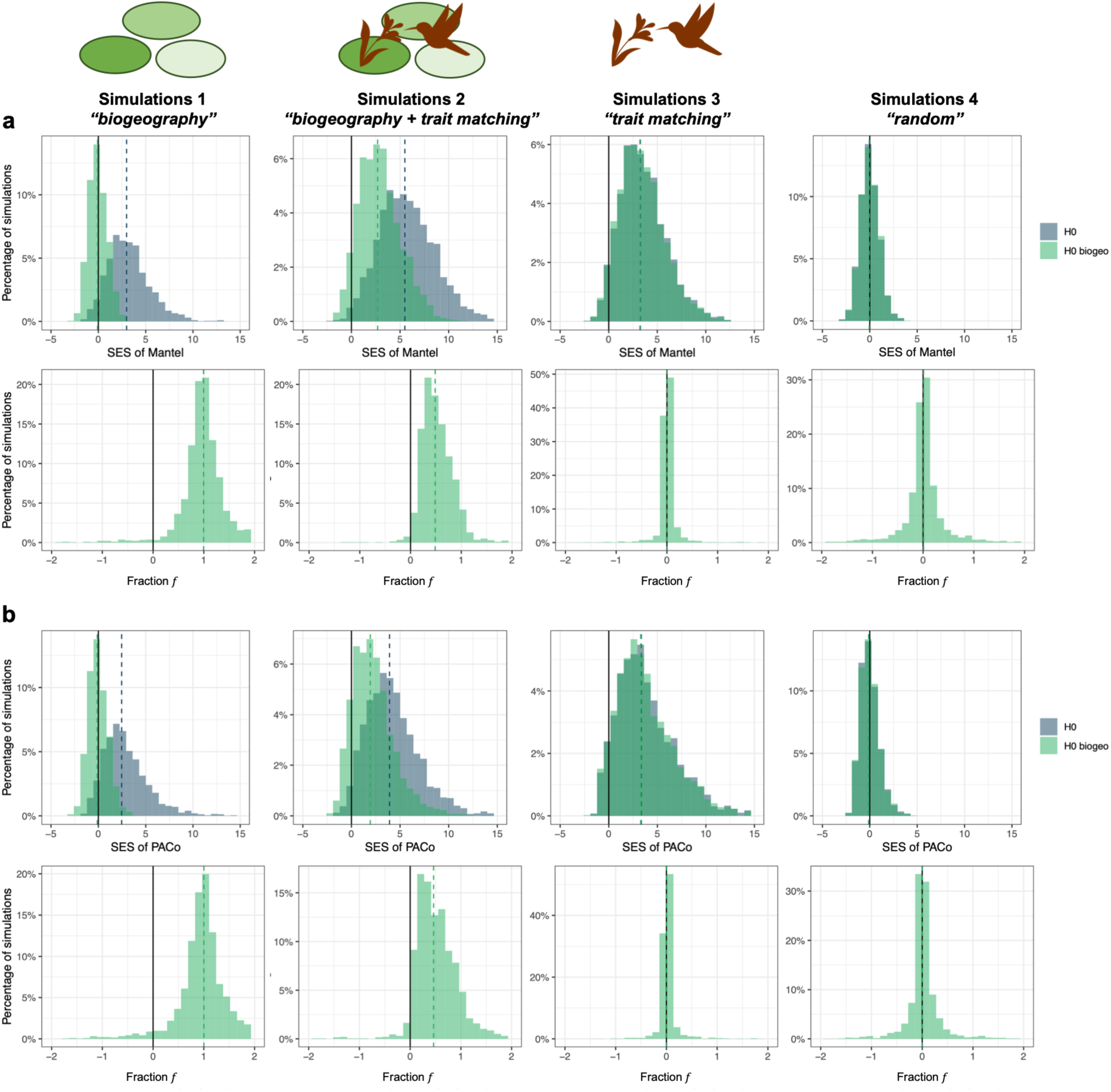
Biogeography-based permutations correctly detect the contribution of biogeography to (co)phylogenetic signal across different simulation scenarios. For each simulation scenario, we show the distributions of standardized effect sizes (SES) under the null model that randomly shuffles host species across the phylogenetic tree (“H0”, in blue) and the null model that shuffles host species only among tips assigned to the same biogeographic area (“H0 biogeo”, in green), as well as the distribution of the fraction *f* of the signal that could be attributed to biogeography. Results are shown for measures of phylogenetic signal based on Mantel tests (a) and cophylogenetic signal based on PACo (b). Each vertical dashed line represents the median of the corresponding distribution.

**Table 1:** Percentage of significant (co)phylogenetic signals under null models with and without biogeographic constraints. For each method (Mantel test or PACo) and simulation scenario, we report the percentage of simulations yielding a p-value below 0.05. Bold values indicate that significant signals were detected in more than 5% of simulations.

| **Simulations** | **Method** | **Percentage of simulations rejecting the null hypothesis** |  |
|  |  | **H0** | **H0 biogeo** |
|---|---|---|---|
| **Simulation 1 (“biogeography”)** | **Mantel test** | **73** | 4 |
|  | **PACo** | **64** | 5 |
| **Simulation 2 (“biogeography + trait matching”)** | **Mantel test** | **93** | **67** |
|  | **PACo** | **81** | **52** |
| **Simulation 3 (“trait matching”)** | **Mantel test** | **66** | **66** |
|  | **PACo** | **73** | **72** |
| **Simulation 4 (“random”)** | **Mantel test** | 4 | 4 |
|  | **PACo** | 5 | 5 |

In Simulation 2 (cophylogenetic signal arising from a combination of biogeography and trait matching), we detected significant (co)phylogenetic signals under both “H0” and “H0 biogeo” for most of the simulations (Table 1). Yet, SES under “H0 biogeo” were lower than under “H0”, while remaining higher than 2 on average (Figure 2). On average, the fraction *f* was 49% and 46% for Mantel tests and PACo, respectively (Table 2), indicating that only half of the signal could be attributed to biogeography.

**Table 2:**
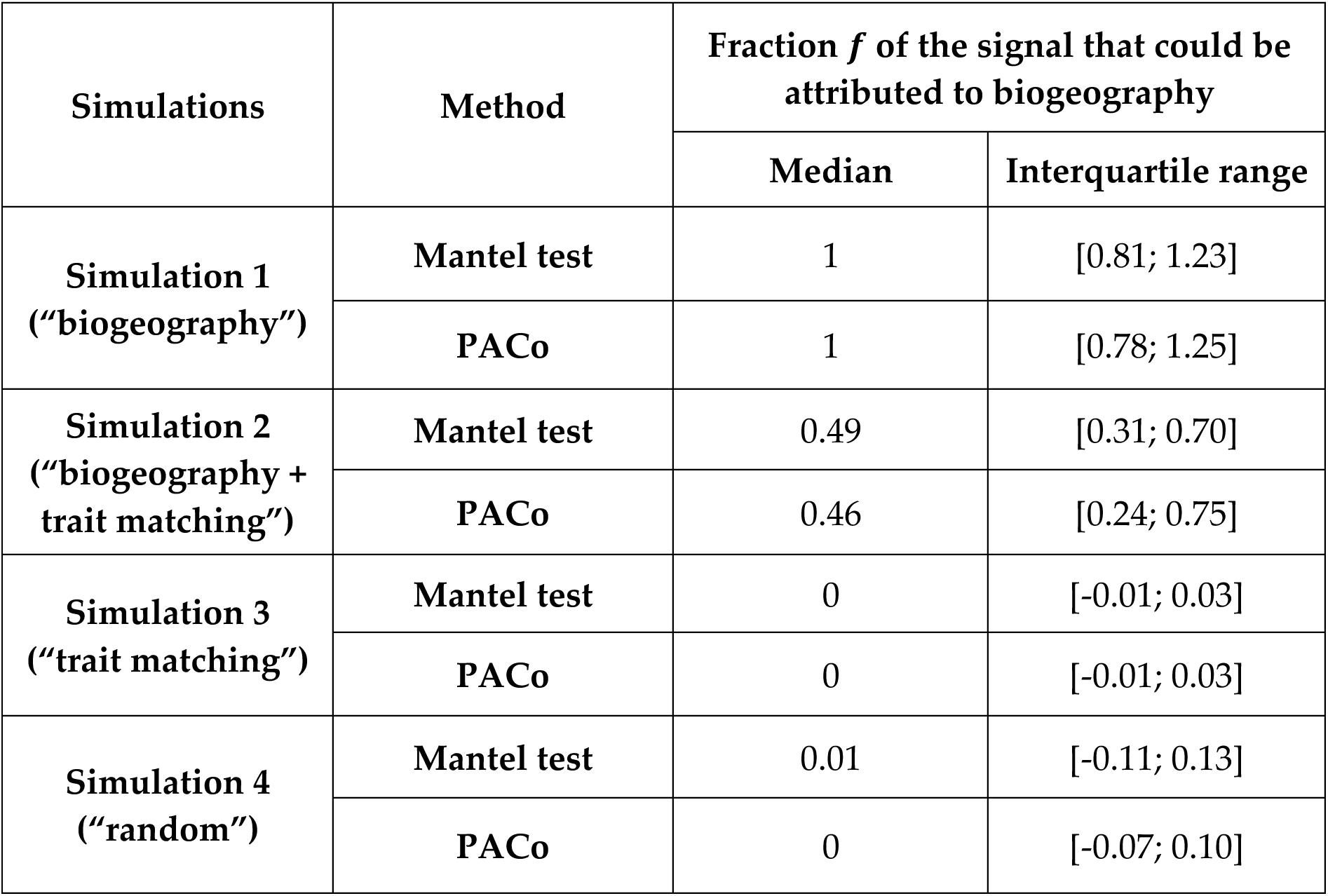
The fraction *f* of the signal that could be attributed to biogeographical signal varies across simulation scenarios:

| **Simulations** | **Method** | **Fraction *f* of the signal that could be attributed to biogeography** |  |
|  |  | **Median** | **Interquartile range** |
|---|---|---|---|
| **Simulation 1<br>(“biogeography”)** | **Mantel test** | 1 | [0.81; 1.23] |
|  | **PACo** | 1 | [0.78; 1.25] |
| **Simulation 2<br>(“biogeography + trait matching”)** | **Mantel test** | 0.49 | [0.31; 0.70] |
|  | **PACo** | 0.46 | [0.24; 0.75] |
| **Simulation 3<br>(“trait matching”)** | **Mantel test** | 0 | [-0.01; 0.03] |
|  | **PACo** | 0 | [-0.01; 0.03] |
| **Simulation 4<br>(“random”)** | **Mantel test** | 0.01 | [-0.11; 0.13] |
|  | **PACo** | 0 | [-0.07; 0.10] |

In Simulation 3 (cophylogenetic signal due to trait matching but not biogeography), significant (co)phylogenetic signals were detected under both “H0” and “H0 biogeo” (Table 1) and SES were similarly distributed under “H0” and “H0 biogeo” and centered above 2 (Figure 2), resulting in *f* values centered on 0 (Table 2).

Finally, in Simulation 4 (no (co)phylogenetic signal), approximately 5% of the simulations yielded a significant (co)phylogenetic signal under both “H0” and “H0 biogeo”. SES values were similarly distributed and centered around 0 under both null models, indicating no systematic departure from either null expectation. The fraction *f* was also centered on 0, as expected when biogeography does not contribute to the (co)phylogenetic signal.

Regarding the behavior of *f*, the fraction of the signal potentially attributable to biogeography, we observed that it converged towards its expected value as the number of host species increased: towards 1 in Simulation 1, and towards 0 in Simulations 3 and 4 (Figure S1). For fewer than 50 host species, *f* was quite variable around its expected value. We found no consistent effects of the other simulation parameters on our results.

Similar results were obtained using ParaFit to assess cophylogenetic signal (Figure S2 and Tables S1 & S2). As expected, eMPRess never detected phylogenetic congruence under either “H0” or “H0 biogeo” across all simulated scenarios (Table S3). In Simulation 5, where multiple areas were allowed per species, (co)phylogenetic signals were detected less frequently under “H0”, as expected given that greater overlap in biogeographic ranges weakened the cophylogenetic signal (hosts and symbionts occupied an average of 1.65 ± s.d. 0.42 areas; Table S4a). As expected, these signals were no longer significant under “H0 biogeo”. The fraction *f* was on average above 0.75, indicating that most of the observed signal could be attributed to biogeography (Table S4b). Finally, partial Mantel tests accounting for biogeography showed similar statistical power but higher false-positive rates, reaching 17% and 32% in Simulations 1 and 5, respectively, where no phylogenetic signal was expected after accounting for biogeography (Table S5).

### Empirical applications

We detected a significant phylogenetic signal in bird gut microbiome composition using a Mantel test (*R* = 0.13, *p* = 0.001 under “H0”), which remained significant after accounting for biogeography (*p* = 0.001 under “H0 biogeo”; Table 3a). The distributions of Mantel correlations (*R*) were similar under both null models (Figure 3a), their standardized effect sizes (SES) were both above 2, and the fraction of the signal potentially attributable to biogeography was negligible (*f* = 0.03 [−0.01, 0.07]). Similar results were obtained for phylosymbiosis in mammals (*R* = 0.27), which remained significant under both “H0” and “H0 biogeo” (Figure 3b, Table 3b). However, the fraction of the signal potentially attributable to biogeography was slightly higher than in birds (*f* = 0.05 [0.03, 0.08]).

**Figure 3:**
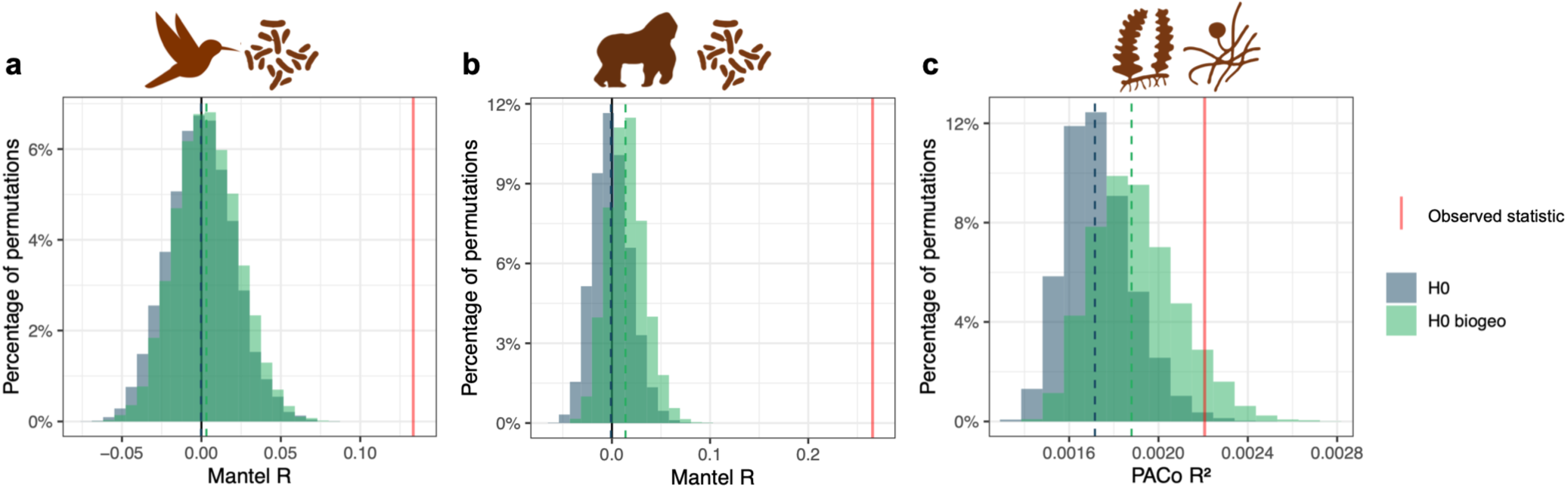
Illustration of biogeography-based permutations applied to the evaluation of phylogenetic signal in the gut microbiome of birds (a) and mammals (b), and cophylogenetic signal in arbuscular mycorrhizal associations (c). For each system, we show the null distributions of the test statistic under the null model that randomly shuffles host species across the phylogenetic tree (“H0”, in blue) and the null model that shuffles host species only among tips assigned to the same biogeographic area (“H0 biogeo”, in green), together with the observed test statistic (red).

**Table 3:** Effect on biogeography on the (co)phylogenetic signals detected in the empirical datasets. For each method, we reported the p-values under both “H0” and “H0 biogeo”, the standardized effect sizes (SES) of each null model, and the fraction *f* of the signal that could be attributed to biogeography (with its 95% subsampling interval).

| **a) Phylogenetic signal in the gut microbiome composition of birds:** |  |  |  |  |  |
| Mantel’s R | p-value under H0 | p-value under H0 biogeo | SES under H0 | SES under H0 biogeo | fraction *f* |
|---|---|---|---|---|---|
| 0.13 | 0.001 | 0.001 | 6.41 | 6.47 | 0.03 [-0.01,0.07] |
| **b) Phylogenetic signal in the gut microbiome composition of mammals:** |  |  |  |  |  |
| Mantel’s R | p-value under H0 | p-value under H0 biogeo | SES under H0 | SES under H0 biogeo | fraction *f* |
| 0.26 | 0.001 | 0.001 | 13.9 | 13.3 | 0.05 [0.03,0.08] |
| **c) Cophylogenetic signal in the arbuscular mycorrhizal symbiosis:** |  |  |  |  |  |
| PACo R<sup>2</sup> | p-value under H0 | p-value under H0 biogeo | SES under H0 | SES under H0 biogeo | fraction *f* |
| 0.002 | 0.006 | 0.07 | 3.09 | 1.59 | 0.35 [0.20,0.51] |

In arbuscular mycorrhizal symbioses, we detected a low but significant cophylogenetic signal using PACo (*R*^2^ = 0.002, *p* = 0.006 under “H0”; Figure 3c, Table 3c). However, when constraining permutations by plant biogeography, the cophylogenetic signal was no longer significant (*p* = 0.07 under “H0 biogeo”). The null distributions of PACo R^2^ values differed between the two null models, with higher values under “H0 biogeo” than under “H0”, consistent with a lower standardized effect size (SES) under “H0 biogeo” (SES=1.59 < 2) than under “H0” (SES=3.09). The fraction of the cophylogenetic signal that could be attributed to biogeography was *f* = 0.35 [0.20, 0.51]., indicating that 35% of the deviation from randomness could be attributed to present-day species distributions.

## Discussion

Observed phylogenetic patterns in species interactions can be affected by biogeography, which can lead to misinterpretations if it is ignored. To assess the extent to which biogeography alone can contribute to phylogenetic patterns of species interactions, we developed and automated a permutation-based approach to account for biogeography when testing for phylogenetic structure. We validated our approach using simulations and demonstrated its applicability to a variety of ecological networks through three empirical examples.

Our simulations revealed that the permutation-based approach can successfully detect when biogeography contributes to phylogenetic patterns in species interactions. By comparing null expectations under a model that randomly shuffles all host species (“H0”) with those under a model that only shuffles host species occurring in the same biogeographic area (“H0 biogeo”), the three methods we tested—Mantel tests, PACo, and ParaFit—correctly identified the simulated scenarios in which biogeography contributed to the (co)phylogenetic signals. These methods had a false-positive rate of 5%, as expected given our significance threshold (*α* = 5%), substantially lower than that of partial Mantel tests accounting for biogeography, which are known to have severe limitations (Guillot & Rousset 2013). They also showed satisfactory statistical power, ranging from 0.6 to 1 across simulation scenarios. (Co)phylogenetic signal was not always detected in scenarios where it was simulated, confirming the moderate statistical power of these tests (Harmon & Glor 2010; Perez-Lamarque *et al*. 2022). We only evaluated the performance of eMPRess under simulated scenarios that did not generate phylogenetic congruence, and observed a low false-positive rate. Further assessments would require dedicated simulations generating phylogenetic congruence while accounting for biogeography, which would require more complex simulation models.

Comparing p-values under both null models and the fraction of the signal that could be attributed to biogeography (*f*) provide complementary information for interpreting results, allowing us to distinguish four main outcomes. First, when a significant (co)phylogenetic signal under “H0” is no longer significant under “H0 biogeo” and *f* is close to 1, the results are consistent with the possibility that biogeography alone could generate the observed signal. Second, when the signal remains significant under “H0 biogeo” and *f* is intermediate between 0 and 1, biogeography may explain part of the observed signal, but the remaining signal suggests that biogeography alone is insufficient to account for the observed pattern. Third, when the signal remains significant under “H0 biogeo” but *f* is close to 0, biogeography does not appear to contribute substantially to the signal, at least at the spatial scale considered. Finally, when the signal is not significant under either “H0” or “H0 biogeo”, there is no evidence of a (co)phylogenetic signal.

When the fraction *f* takes an intermediate value between 0 and 1, it suggests that accounting for biogeography reduces the departure from the unconstrained null model but does not eliminate it. However, as demonstrated by our simulations, the distribution of *f* does not provide clear thresholds to distinguish between negligible, partial, and complete contributions of biogeography to the signal. The variance of *f* around its expected value can be substantial, and the statistic can sometimes take negative values. Negative values of *f* may arise when species distributions are phylogenetically overdispersed (*i.e.* closely related species tend to occur in different biogeographic areas (Webb *et al*. 2002)), a scenario that we did not consider in our simulations. In addition, the denominator of *f*, (*X_obs_* − *m_H_*_0_), tends toward 0 when there is no phylogenetic signal, which can lead to an unstable ratio. Therefore, we propose repeatedly subsampling the initial dataset to quantify the uncertainty surrounding the estimate of *f* and assess its robustness. We also recommend interpreting *f* alongside the visual comparisons of the null distributions of the test statistic under “H0” and “H0 biogeo” and their associated standardized effect sizes (SES). Indeed, the SES under each null model provide complementary information, as absolute SES values larger than 2 indicate substantial deviations from the null expectation. Together, these different outputs show how accounting for biogeography affects the null expectation of the test statistic, as illustrated by our empirical applications.

Importantly, a p-value that becomes non-significant under “H0 biogeo” or a value of *f* greater than 0 does not demonstrate a contribution of biogeography. Rather, if observed, such results indicate that we cannot exclude the possibility that biogeography contributes to the observed phylogenetic patterns. The fraction *f* is defined as the proportion of the deviation from the unconstrained null expectation that is reduced when biogeography is taken into account. We therefore chose to interpret *f* as the fraction of the signal that “could” be attributed to biogeography, but it does not provide any causal evidence of such a contribution. Indeed, other unmeasured or untested factors may be correlated with biogeographic distributions and responsible for the observed (co)phylogenetic signal, with biogeography acting only as an indirect correlate (Althoff *et al*. 2014; Blasco-Costa *et al*. 2021). Biogeography and trait matching may also directly covary, as the geographic mosaic theory of coevolution suggests that selection on interacting traits varies across space (Thompson 2019). Finally, even if biogeography does contribute to the observed phylogenetic structure, it does not provide information about the underlying processes that shape species distributions, including dispersal constraints and environmental filtering.

Assessing the contribution of biogeography also requires defining biogeographic areas at a biologically meaningful scale. The appropriate scale will vary depending on the system considered: defining distinct areas may be straightforward in some systems, such as island archipelagos, but more difficult when clear barriers are absent and species ranges overlap across continuous distributions. In addition, our permutation approach requires each host species to be assigned to a single biogeographic area. When host species occur across several areas, one area can be selected at random, or the area where the species has the most recorded ecological interactions can be chosen as its representative area. We showed using simulations that our approach is robust to some extent to this assumption, as it correctly identified the effect of biogeography when a single area is randomly selected for species occurring across multiple areas. Systems in which many hosts are widespread across multiple biogeographic areas may be less suitable for this permutation-based approach. However, the prevalence of widespread generalist species, *e.g.* with high dispersal capacity, may also suggest that biogeography is not a major driver of interaction structure in these systems. Ultimately, explicitly modelling changes in species distributions throughout their diversification (Landis *et al*. 2013), together with the evolution of their associated interaction networks, will be necessary to better disentangle the processes underlying the observed signal (Pigot & Etienne 2015). However, current models of ancestral network evolution do not yet jointly reconstruct biogeographic history (Braga *et al*. 2020; Perez-Lamarque *et al*. 2026). Meanwhile, this permutation-based approach represents an easy way to assess the effect of biogeography on phylogenetic patterns of species interactions.

In bird gut microbiomes, our empirical application revealed almost no differences in the null expectations of phylogenetic signal between models that did or did not account for biogeography. This suggests that the phylogenetic conservatism of biogeographic distributions does not substantially contribute to the phylosymbiosis observed in bird gut bacterial communities, at least at the level of biogeographic realms. Importantly, this does not rule out an effect of biogeography at finer spatial scales, which we did not investigate. Yet, this result is consistent with previous findings that bird gut microbiome composition is not strongly associated with biogeography or host diet, in contrast to mammalian gut microbiomes, for which biogeography may explain a small fraction of the phylosymbiosis, as reflected by a weak but positive value of *f* (Song *et al*. 2020; Trevelline *et al*. 2020; Perez-Lamarque *et al*. 2023). This may be explained by the higher dispersal capacities of birds compared to mammals that reduce the effect of biogeographic constraints. When analyzing cophylogenetic signal in arbuscular mycorrhizal associations, we found that the signal was no longer significant when accounting for biogeography. This indicates that we cannot exclude the possibility that conservatism of plant biogeography alone, or other traits correlated with biogeography, contributes to the observed cophylogenetic signal (Bodin *et al*. 2026). Yet, the estimated fraction *f* was 0.35, suggesting that biogeography accounts for only part of the observed cophylogenetic signal. Other processes may also contribute to this signal, although their effects may be difficult to detect given the limited statistical power. This result is nevertheless consistent with the low specificity of mycorrhizal associations (Sanders 2003) and suggests that plant biogeography, which is structured at the level of the biogeographic realms considered here, may contribute to the structure of these associations at global scale (Davison *et al*. 2015).

The user-friendly and computationally efficient functions implemented in the new R-package EVOLI facilitate the routine assessment of biogeographic effects when investigating (co)phylogenetic signal in species interaction networks across large spatial scales. For any empirical system, they allow researchers to derive null expectations for the phylogenetic structure potentially arising from biogeography alone, thereby reducing the risk of misinterpreting the role of other processes (e.g. trait matching) in structuring species interaction networks. More generally, these null models, which constrain permutations to hosts sharing a given characteristic, could be extended to other host traits (e.g. diet or phenology), making the functions applicable beyond biogeography alone.

Altogether, this permutation-based approach provides a simple and fast way to evaluate whether biogeography could explain the phylogenetic structure of species interactions. By identifying patterns that could arise from biogeography, it also provides a starting point for investigating the processes underlying these patterns and shaping the evolution and assembly of species interaction networks.

## Acknowledgments

This work was performed using HPC resources from GENCI-IDRIS (Grant 2022-AD010313735).

## Author Contributions

YI, AS, and BPL designed the study. BPL performed the analyses and analyzed the data with help from YI and AS. BPL wrote the first version of the manuscript and all authors contributed to the revisions.

## Data accessibility statement

All the functions developed here, as well as an associated tutorial, are available in the R-package EVOLI on GitHub: https://github.com/BPerezLamarque/EVOLI

All scripts and empirical data used in this manuscript are available on Zenodo with the following DOI: https://doi.org/10.5281/zenodo.24285412, which is temporarily accessible only through this link.

