## Supplementary for "Assessing the effect of biogeography on the evolutionary conservatism of species interactions"

**Supplementary Methods:**

**Supplementary Tables:**

**Supplementary Figures:**

**Supplementary References:**

### Supplementary Methods:

#### Supplementary Methods 1: Additional details on the simulations

**Clade simulations:** For each host and symbiont clade, we independently simulated a phylogenetic tree under a birth-death model, with a speciation rate of 0.1 events/Myr and an extinction rate of 0.03 events/Myr, using the function pbtree() from the R package phytools (Revell 2012). These rates were chosen to represent the average values estimated across the tree of life (Morlon *et al.* 2024).

**Biogeographic evolution:** Biogeographic evolution was simulated using a continuous-time Markov process, assuming species occupy one area at a time and shift instantaneously between areas. The number of areas was fixed, between 3 and 5. We simulated independently the biogeographic evolution of the host and the symbiont clades, and then, we retained only simulations generating realistic biogeographic distributions, in which symbionts were present in areas occupied by at least one host species, and *vice versa*. When unrealistic distributions were generated, for example, when symbionts occurred in areas where no host species were present, the simulation was repeated until a realistic scenario was obtained.

**Trait evolution:** In Simulations 2 and 3, we also modelled the evolution of a unidimensional continuous trait involved in trait matching for each host and symbiont clade. We simulated trait evolution independently along each phylogeny under Brownian motion using the function mvSIM() from the R package mvMORPH (Clavel *et al.* 2015), assuming a mean trait value of 10 and an evolutionary variance of 0.5. We then assumed that symbiont specialization, defined as the number of host species with which a given symbiont interacts, follows a Poisson distribution with parameter $\lambda$, sampled between 1 and 1.5. Present-day host-symbiont interaction pairs were then assigned according to a trait-matching function. For each host-symbiont pair occurring in the same biogeographic area, the likelihood of interaction was proportional to $\exp(-\frac{d^2}{2\sigma^2})$, where $d$ is the Euclidian distance between the traits of one host and one symbiont, calculated as $d = \sqrt{(T_{host} - T_{symbiont})^2}$, and $\sigma$ is the niche width (Yoder & Nuismer 2010; Maliet *et al.* 2020). For each simulation, $\sigma$ was sampled between 0.5 and 1.5. Higher $\sigma$ values make interactions between host and symbiont species with different trait values more likely. When no traits were simulated (Simulations 1 and 4), present-day host-symbiont interaction pairs were picked randomly among cooccurring species.

For each scenario, parameter values were preliminarily chosen to generate the intended patterns in terms of phylogenetic signal in species distributions and/or phylogenetic signal in trait values.

#### Supplementary Methods 2: Running the analyses assessing phylogenetic congruence using eMPRess

Phylogenetic congruence was assessed using the command-line version of eMPRess, with the commands “python empress_cli.py reconcile” to reconcile the trees. Because eMPRess cannot handle symbiont species interacting with multiple host species, we randomly subsampled one host per symbiont species (Su *et al.* 2022; Perez-Lamarque & Morlon 2024) before running the analyses. We assigned a cost of 1 to each of the three event types considered: host transfer, duplication, and loss.

To assess the significance of the reconciliation, we used “python empress_cli.py p-value”, which randomly permutes host species to generate the null model “H0”. To generate the biogeography-based null model (“H0 biogeo”), we independently permuted host species in R while preserving their biogeographic distributions. Each permuted dataset was then separately analyzed with eMPRess, and the resulting reconciliation costs were compared with the original cost to calculate the p-value under “H0 biogeo”.

Due to computational constraints, and because none of the simulated scenarios was expected to generate phylogenetic congruence, we ran eMPRess on only 200 simulations per scenario and assessed significance using 100 permutations under both “H0” and “H0 biogeo”. We reported one-sided p-values under both null models, which were computed as the proportion of randomized reconciliation costs lower than or equal to the observed reconciliation costs.

### Supplementary Methods 3: Empirical applications

Data on the composition of bacterial gut microbiomes of birds and mammals using 16S rDNA metabarcoding were extracted from Song *et al.* (2020). For each bird or mammal species, we considered the average gut microbiome composition at the bacterial order level, following Perez-Lamarque *et al.* (2023). The final dataset encompassed 261 bird species and 207 eutherian mammal species sampled worldwide. The phylogenetic tree of birds was extracted from the mega-phylogeny of Jetz *et al.* (2012) and the tree of mammals was extracted from the mega-phylogeny of Upham *et al.* (2019). We assigned each bird or mammal species the biogeographic realm in which the species was most frequently sampled and evaluated the contribution of biogeography to the phylogenetic signals in gut microbiome composition, *i.e.* the phylosymbiosis. Phylosymbiosis was assessed separately for birds and mammals using Mantel tests based on weighted Jaccard distances, with permutations that either constrained or not biogeography.

We then evaluated the contribution of biogeography to cophylogenetic signal in mycorrhizal symbioses between plants and their associated arbuscular mycorrhizal fungi using the global-scale mycorrhizal network, based on the MaarjAM database (Öpik *et al.* 2010) and plant and fungal phylogenetic reconstructions from Perez-Lamarque *et al.* (2020). The final dataset encompassed 490 plant species and 351 fungal taxa. Cophylogenetic signal was assessed using PACo, with permutations that either constrained or not biogeography of the plant species, based on the assignment of each plant species to the biogeographic realm in which it was most abundant.

We also verified that species biogeographic distributions were phylogenetically structured in these systems. We assessed this pattern using Mantel tests between pairwise phylogenetic distances and biogeographic distances, defined as 0 if the pair of species occurs in the same biogeographic area, and 1 otherwise. We detected significant, albeit weak, phylogenetic signal in biogeographic distributions at the level of biogeographic realms for birds ($R = 0.05$, $p = 0.002$), mammals ($R = 0.08$, $p = 0.001$), and plants ($R = 0.10$, $p = 0.001$).

Finally, we assessed the robustness of our results to the choice of biogeographic area assigned to each species. Rather than assigning each species to its most frequently sampled biogeographic realm, we randomly assigned it to one of the realms in which it occurs. Results were qualitatively similar under both approaches (not shown).

### Supplementary Tables:

**Supplementary Table 1: Percentage of significant cophylogenetic signals using ParaFit when accounting or not for biogeography in the null expectations.**
For each type of simulations, we reported the percentage of simulations that present a p-value lower than 0.05. Bold values indicate significant signals recovered in more than 5% of the simulations.

| **Simulations** | **Percentage of simulations rejecting the null hypothesis** | |
| --- | --- | --- |
| | **H0** | **H0 biogeo** |
| **Simulation 1** | 53 | 6 |
| **Simulation 2** | 63 | 39 |
| **Simulation 3** | 76 | 75 |
| **Simulation 4** | 5 | 5 |

**Supplementary Table 2: The fraction $f$ of the signal that could be attributed to biogeographical signal using ParaFit varies depending on the type of simulations:**

| **Simulations** | **Fraction of the signal attributed to biogeography** | |
| --- | --- | --- |
| | **Median** | **Interquartile range** |
| **Simulation 1** | 0.99 | [0.74; 1.25] |
| **Simulation 2** | 0.47 | [0.16; 0.89] |
| **Simulation 3** | 0 | [-0.01; 0.03] |
| **Simulation 4** | 0 | [-0.06; 0.08] |

**Supplementary Table 3: Percentage of significant phylogenetic congruence using eMPRess when accounting or not for biogeography in the null expectations.**
For each type of simulations, we reported the percentage of simulations that present a p-value lower than 0.05 and a number of host transfers lower than the number of cospeciation.

| **Simulations** | **Percentage of simulations rejecting the null hypothesis** | |
| --- | --- | --- |
| | **H0** | **H0 biogeo** |
| **Simulation 1** | 0 | 0 |
| **Simulation 2** | 0 | 0 |
| **Simulation 3** | 0 | 0 |
| **Simulation 4** | 0 | 0 |

**Supplementary Table 4: Results obtained for Simulations 5:**

**a) Percentage of significant (co)phylogenetic signals when accounting or not for biogeography in the null expectations:** For each type of simulations, we reported the percentage of simulations that present a p-value lower than 0.05. Bold values indicate significant signals recovered in more than 5% of the simulations.

| **Simulation 5** | **Percentage of simulations rejecting the null hypothesis** | |
| --- | --- | --- |
| | **H0** | **H0 biogeo** |
| **Mantel test** | **52** | 5 |
| **PACo** | **33** | 4 |
| **ParaFit** | **30** | 4 |

**b) The fraction $f$ of the signal that could be attributed to biogeographical signal:**

| **Simulation 5** | **Fraction of the signal attributed to biogeography** | |
| --- | --- | --- |
| | **Median** | **Interquartile range** |
| **Mantel test** | 0.80 | [0.26; 1.24] |
| **PACo** | 0.75 | [0.14; 1.22] |
| **ParaFit** | 0.91 | [0.56; 1.19] |

**Supplementary Table 5: Percentage of significant phylogenetic signals when accounting or not for biogeography in the null expectations using simple Mantel tests, or using Partial Mantel tests:** For each type of simulations, we reported the percentage of simulations that present a p-value lower than 0.05. Bold values indicate significant signals recovered in more than 5% of the simulations.

| **Simulations** | **Percentage of simulations rejecting the null hypothesis** | | |
|---|---|---|---|
| | **Simple Mantel test** | | **Partial Mantel test** |
| | **H0** | **H0 biogeo** | |
| **Simulation 1 (“biogeography”)** | **73** | 4 | **17** |
| **Simulation 2 (“biogeography + trait matching”)** | **93** | **67** | **75** |
| **Simulation 3 (“trait matching”)** | **66** | **66** | **77** |
| **Simulation 4 (“random”)** | 4 | 4 | 4 |
| **Simulation 5 (“biogeography with multiple areas)”)** | **52** | 5 | **32** |

### Supplementary Figures:

**Supplementary Figures 1: The fraction $f$ of the signal that could be attributed to biogeography converges towards its expected value as the number of host species increased:**

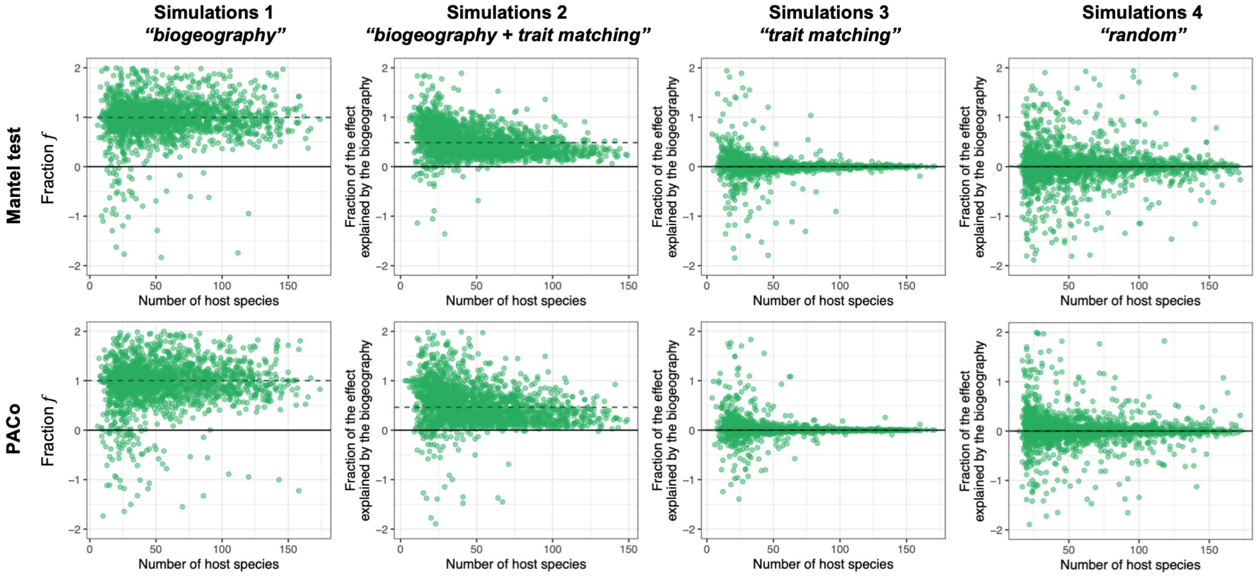

**Supplementary Figures 2: Biogeography-based permutations correctly detect the contribution of biogeography to cophylogenetic signal using ParaFit under different simulated scenarios.**

For each simulation scenario, we show the distributions of standardized effect sizes (SES) under the null model that randomly shuffles host species across the phylogenetic tree (“H0”, in blue) and the null model that shuffles host species only among tips with the same biogeographic distribution (“H0 biogeo”, in green), as well as the distribution of the fraction $f$ of the signal that could be attributed to biogeography.

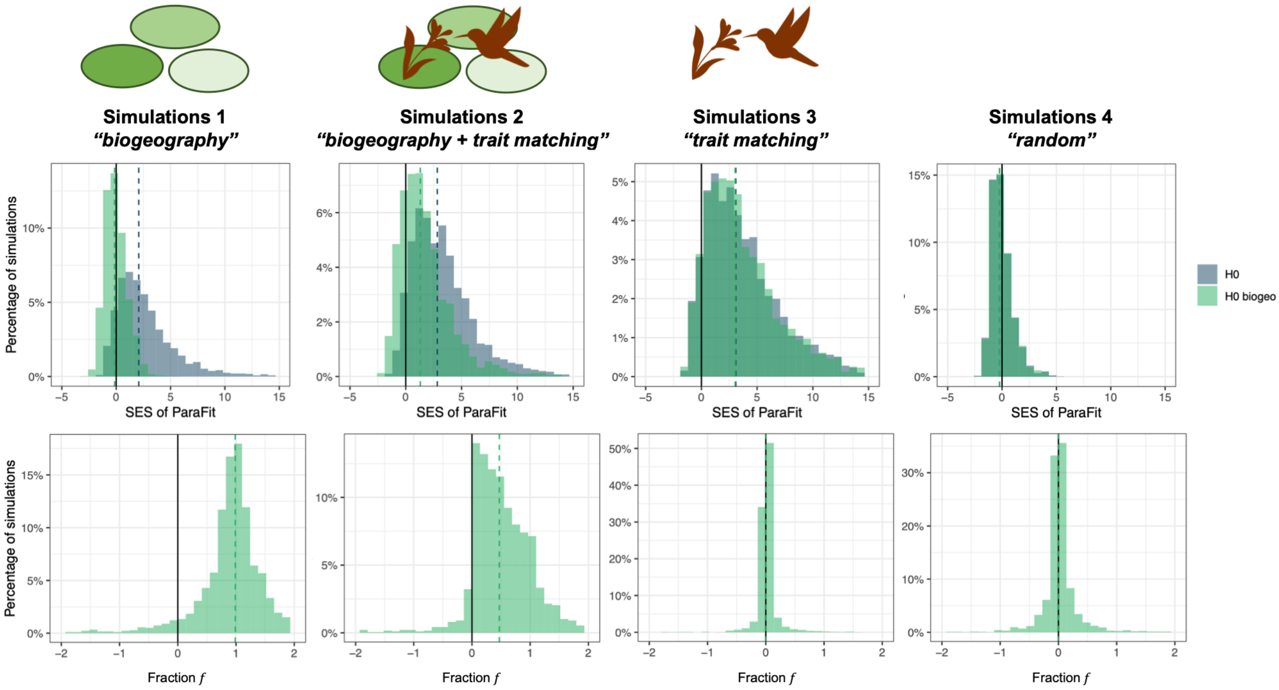
